# Adaptive multi-scale graph learning enhances structural resolution in spatial transcriptomics

**DOI:** 10.64898/2026.11.28.769829

**Authors:** Shuwen Liu, Wenjing Li, Wenming Cao

## Abstract

Spatial transcriptomics (ST) maps tissue organization by pairing gene expression with spatial coordinates, yet conventional graph-based methods often oversmooth distinct adjacent regions, blurring anatomical boundaries and degrading spatial resolution. To overcome this, we propose BASGA (Boundary-Aware Spatial Graph Autoencoder), a framework for spatial domain identification that couples graph attention representation learning with explicit boundary regularization. BASGA uses a spatial graph attention encoder and an attention-sharing decoder to capture spatially aware embeddings while retaining gene expression fidelity. Fixed edge-wise boundary priors derived from normalized principal components of gene expression drive a margin-based latent separation loss, introduced gradually via a warm-up and ramp-up schedule. Additionally, cross-section spatial links support joint learning across serial tissue sections. Across five ST platforms covering human and mouse brain tissues, BASGA achieves the highest median Adjusted Rand Index (ARI) on the human dorsolateral prefrontal cortex dataset (0.62 on a representative section) and resolves fine hippocampal and olfactory bulb structures in mouse brain datasets, aligning with anatomical references and marker genes. It remains robust across platforms and sequencing depths, while cross-section links improve spatial continuity and consistency over intra-section graphs. Overall, BASGA balances local coherence with sharp boundary preservation for anatomically faithful ST analysis.

## 1. Introduction

Spatial transcriptomics (ST) technologies have opened new opportunities for characterizing tissue organization by enabling gene expression profiles to be analyzed in conjunction with their physical locations, thereby overcoming the loss of spatial context inherent to conventional dissociated-cell transcriptomics [15, 17, 23]. Recent technological developments have produced complementary sequencing-based and imaging-based platforms with different acquisition characteristics. Sequencing-based platforms (such as the original spatial transcriptomics assay, high-definition spatial transcriptomics, Slide-seq, and Slide-seqV2) offer transcriptome-wide coverage at spot, bead, or near-cellular resolution [19, 23, 24, 30], whereas imaging-based technologies (including MERFISH, STARmap, and seqFISH+) deliver highly multiplexed gene detection at cellular or subcellular resolution [2, 5, 32]. Preserving the link between molecular profiles and physical tissue coordinates allows researchers to investigate spatially organized cell populations, tissue microenvironments, developmental dynamics, and disease-related structures [15, 17]. Within this analytical landscape, spatial domain identification aims to partition tissues into anatomically and transcriptionally coherent regions, providing a structural basis for examining localized biological functions and molecular heterogeneity, as exemplified by the delineation of cortical layers and white matter in the human dorsolateral prefrontal cortex (DLPFC) [13]. However, reliable spatial domain identification is hindered by cross-platform variation in dimensionality, sparsity, resolution, and array geometry [2, 5, 13, 19, 23, 24, 30, 32]. Each spatial unit yields a sparse, high-dimensional expression vector susceptible to sequencing depth fluctuations, technical noise, and variable transcript detection efficiency. Moreover, tissue architecture does not follow a globally smooth molecular field: adjacent units within a single anatomical compartment generally exhibit concordant expression, whereas physically neighboring units straddling distinct compartments often undergo abrupt transcriptional shifts. Consequently, physical proximity alone cannot guarantee biological affinity, particularly near narrow tissue boundaries where uniform neighborhood aggregation injects cross-domain contamination and obscures local transitions. Differences in spatial sampling density across platforms further render meaningful neighborhood construction contingent upon experimental resolution and tissue morphology. To overcome these limitations, a domain identification model must exploit both local spatial structure and transcriptional similarity while preventing oversmoothing across distinct biological regions.

Computational methods for ST preprocessing, dimensionality reduction, neighborhood construction, spatial statistics, and visualization [4, 16, 25, 33], progressing from identifying spatially variable gene gradients with tools like SpatialDE, SPARK, and SPARK-X [26, 27, 39] to delineating spatial domains by integrating molecular profiles with tissue architecture. Toward domain identification, probabilistic models such as BayesSpace impose spatial neighborhood priors, whereas graph-based approaches learn context-aware embeddings over spatial proximity graphs: SpaGCN fuses expression, coordinates, and histology via graph convolution [7]; STAGATE applies adaptive graph attention within an expression-reconstruction framework [3]; SEDR pairs autoencoding with variational graph learning [36]; and DeepST incorporates tissue morphology [35]. Subsequently, GraphST and SpaceFlow introduce contrastive learning and spatial regularization [12, 18], Spatial-MGCN and STMGCN integrate multi-view graphs [21, 31], and recent methods move beyond spot-level clustering, with BANKSY augmenting neighborhood features, BASS extending Bayesian inference across scales and samples, and MENDER and CellCharter modeling multicellular niches [11, 22, 28, 37]. In spite of this methodological diversity, benchmark results exhibit substantial variability across datasets and platforms [9], partly because graph-based convolution and attention mechanisms [3, 7, 12, 21, 31, 35, 36, 38] aggregate signals across edges connecting distinct molecular regions, potentially blurring sharp transcriptional boundaries. Adaptive attention mechanisms [10, 29] modulate the contributions of neighboring nodes, while graph autoencoders [6] emphasize reconstruction fidelity. However, neither explicitly constrains latent representations across molecularly discontinuous edges, leaving them susceptible to cross-domain homogenization. To address this limitation, we introduce a boundary-aware objective that weights latent separation penalties using fixed, independently estimated edge-level molecular discontinuity scores, explicitly incorporating local transcriptional boundaries into spatial representation learning.

To resolve sharp boundaries while preserving local molecular context, we propose a Boundary-Aware Spatial Graph Autoencoder (BASGA) that integrates expression reconstruction with boundary-weighted latent separation on a radius-based spatial graph. A graph-attention encoder aggregates neighborhood features into compact embeddings, while an attention-sharing decoder reconstructs input profiles to preserve molecular fidelity [3, 6, 29]. To mitigate cross-boundary oversmoothing without altering graph topology, BASGA quantifies normalized expression discrepancies across all non-self edges in a 30-dimensional PCA space [8], standardizes them graph-wide, and maps them through a sigmoid function to obtain fixed, continuous boundary priors. These priors weight a margin-based loss on normalized embeddings, penalizing insufficient separation of neighboring spots through a warm-up and ramp-up schedule that stabilizes optimization before full boundary enforcement. The same objective extends to serial sections through a heterogeneous spatial graph, without requiring slice-specific alignment losses. Following registration to a common planar coordinate system, spatially proximal spots in adjacent sections are connected across slices, while within-section and cross-section edges retain their distinct geometric semantics through slice-aware neighborhood construction. The resulting unified graph is processed by the same encoder–decoder architecture and separation objective. Finally, the embeddings support spatial domain identification using Gaussian mixture models or Louvain clustering and topological visualization with UMAP and PAGA [1, 14, 20, 34], while decoder reconstructions provide a quantitative measure of molecular fidelity.

The contributions of this work are summarized as below:

- We develop BASGA, which integrates radius-based spatial neighborhood construction, graph attention-based representation learning, and expression reconstruction to obtain spatially informed latent representations from gene expression profiles and spatial coordinates.
- We introduce an edge-wise boundary estimation strategy based on normalized 30-dimensional PCA representations, in which standardized expression discrepancies are transformed into continuous sigmoid weights and kept fixed during training, providing an independent measure of potential domain transitions.
- We formulate a latent-space regularization term that penalizes insufficient separation between neighboring measurement points according to their predefined boundary weights, and combine it with expression reconstruction through a warm-up and progressive regularization schedule to reduce cross-boundary representation mixing.

## 2. Methodology

Spatial transcriptomics integrates gene expression profiles with two- or three-dimensional tissue coordinates, enabling spatial domain identification through the partitioning of measurement locations into regions with coherent transcriptional patterns and spatial organization. Although spatially adjacent locations often exhibit similar expression profiles, this assumption may not hold across tissue boundaries, where neighboring locations can belong to distinct molecular domains. Unrestricted neighborhood aggregation may consequently introduce cross-domain information and homogenize latent representations, obscuring transcriptional boundaries and impairing domain identification.

To address this issue, we propose a boundary-aware spatial graph autoencoder (BASGA) that integrates spatial graph attention with fixed molecular boundary priors to regulate latent representation learning. BASGA first aggregates gene expression features over spatial neighborhoods through an attention mechanism and reconstructs the input expression profiles to preserve transcriptional information. Meanwhile, it quantifies expression dissimilarity between spatially adjacent locations using the preprocessed expression matrix and converts these measurements into fixed edge weights. Larger weights are assigned to edges with greater molecular dissimilarity, imposing stronger separation constraints on their connected nodes in the latent space. Joint optimization of expression reconstruction and boundary-aware separation thus enables BASGA to exploit within-domain spatial dependencies while suppressing cross-domain information mixing. The overall framework is illustrated in Fig. 1.

**Figure 1:**
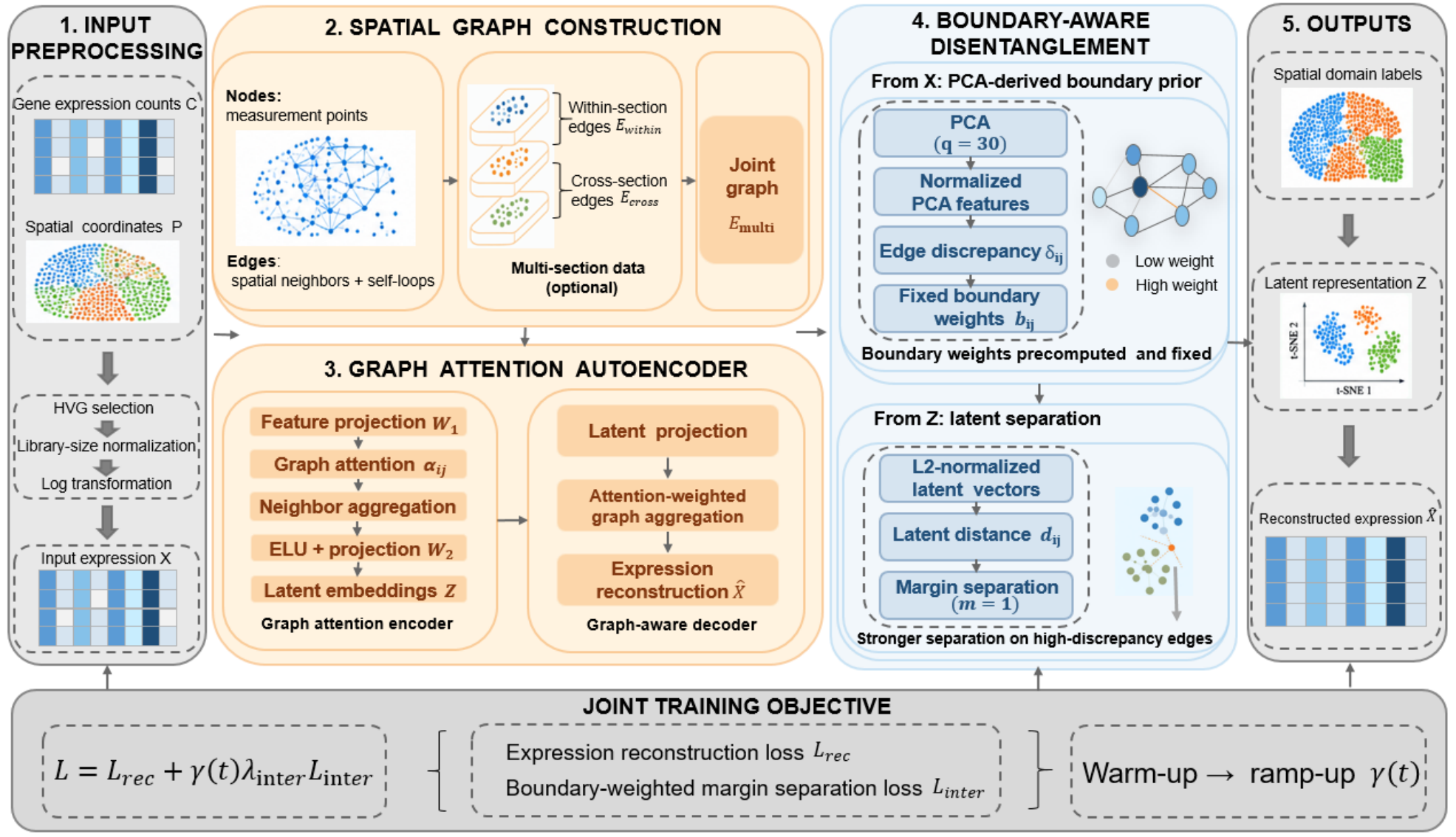
Overview of the proposed BASGA model, integrating graph attention-based reconstruction, boundary-aware latent separation, and cross-section spatial modeling for spatial domain identification.

Throughout this study, a “measurement point” denotes an observational unit characterized by spatial coordinates and a gene expression profile. Depending on the sequencing platform, it represents a capture spot (e.g., Visium), a capture bead (e.g., Slide-seq), or an individual cell (e.g., STARmap), each corresponding to a node in the spatial graph. For a dataset comprising *N* points and *G* input genes, let **x**_*i*_ ∈ ℝ^*G*^ and **p**_*i*_ ∈ ℝ^2^ denote the expression profile and planar coordinates of measurement point *i*, respectively. The expression profiles are stacked row-wise into *X* ∈ ℝ^*N*×*G*^, while the spatial coordinates are used to construct the spatial graph 𝒢. Based on these inputs, BASGA jointly learns latent representations and reconstructs the gene expression matrix:

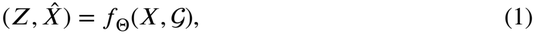

where Θ denotes the autoencoder parameters, 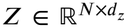 is the latent representation matrix of dimensionality *d*_*z*_, and 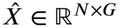 is the reconstructed expression matrix. 𝒢 specifies the spatial neighborhood structure, attention coefficients determine the contribution of neighboring nodes to feature aggregation, and molecular boundary weights regulate the latent separation of spatially adjacent nodes.

### 2.1. Data Pre-processing and Spatial Neighborhood Construction

Each measurement point is associated with a gene expression profile and spatial coordinates. After data loading, the two data sources are aligned using measurement point identifiers to ensure consistent indexing. *X* and 𝒢 serve as the model inputs, with each row of *X* corresponding to the node with the same index in 𝒢. Specifically, *X* records the gene expression profiles, whereas 𝒢 encodes spatial connections between neighboring measurement points. All datasets undergo a consistent preprocessing pipeline, with dataset-specific criteria applied to initial gene filtering. Highly variable gene (HVG) selection is then performed on the raw expression counts before normalization to identify the 3,000 most variable genes. Subsequently, the expression counts of all genes retained after initial filtering are normalized by the total counts of each measurement point and log-transformed. The resulting matrix is restricted to the selected 3,000 HVGs to construct the final model input, while spatial coordinates are processed independently to establish the spatial neighborhoods.

Let 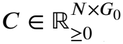 denote the expression matrix after initial gene filtering but before total-count normalization, where *N* and *G*_0_ represent the numbers of measurement points and retained genes, respectively, and *C*_*ig*_ denotes the expression count of gene *g* at measurement point *i*. HVG selection identifies genes with substantial expression variability across measurement points while accounting for the dependence of variance on mean expression. This adjustment is necessary because highly expressed genes tend to exhibit greater raw variance simply due to their larger count magnitudes. Ranking genes by raw variance alone may therefore favor highly expressed genes while overlooking lower-abundance genes with potentially informative spatial expression patterns, such as localized upregulation. To address this issue, we adopt the Seurat v3 method implemented in Scanpy, which models the mean–variance relationship and ranks genes according to their normalized variability.

First, for each gene *g*, we compute the mean expression *µ*_*g*_ and sample variance 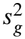 across all *N* measurement points:

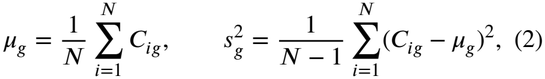

where *µ*_*g*_ denotes the mean expression of gene *g* across all measurement points, and 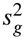 represents its expression variance. Genes with zero variance are excluded, and a local quadratic regression is fitted to the remaining genes, using log_10_ *µ*_*g*_ as the predictor and 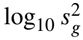 as the response, with a smoothing bandwidth of 0.3. The fitted trend, denoted by *f*, estimates the expected variance at each mean expression level and is subsequently used to derive the reference standard deviation ŝ_*g*_ for each gene:

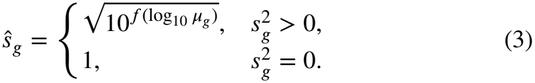

To prevent a small number of extreme expression values from disproportionately skewing gene rankings, expression values used for scoring are clipped at 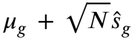. The standardized variation score is computed as below:

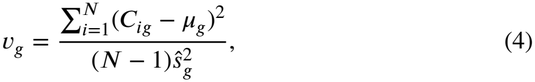

where 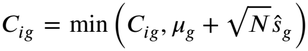. Genes are ranked by descending *v*_*g*_, and the top 3,000 are selected to form the input gene set ℋ. Clipping is applied only when computing variability scores; the original counts *C*_*ig*_ are retained for model input.

To account for differences in library sizes across measurement points, the expression counts of each selected gene *g* ∈ ℋ are normalized by the corresponding total counts and log-transformed using the natural logarithm:

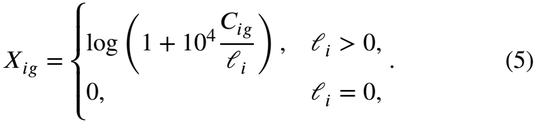

where 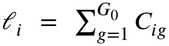 denote the total expression count across all genes retained before HVG selection. After total-count normalization and log transformation, the columns corresponding to ℋ are extracted and re-indexed to form the input matrix *X* ∈ ℝ^*N*×*G*^. Zero-count locations remain unchanged, while the resulting log transformation reduces the influence of highly abundant transcripts. Principal component features are subsequently extracted from *X* to construct the boundary priors.

For a single tissue slice, each measurement point corresponds to a node in the spatial graph, with *V* = {1, …, *N*}. Let **p**_*i*_ and **p**_*j*_ denote the spatial coordinates of nodes *i* and *j*, respectively. Their Euclidean distance, ‖**p**_*i*_ −**p**_*j*_ ‖_2_, is used to identify spatial neighbors within a radius *r*_*s*_, forming an undirected edge set without self-loops:

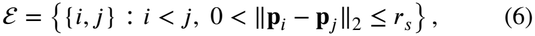

where the ordering *i* < *j* ensures that each undirected edge is stored only once. For message passing, each spatially neighboring pair (*i, j*) is represented by two directed edges, *i* → *j* and *j* → *i*, enabling bidirectional information exchange. A self-loop is also added to each measurement point to preserve its own features during message aggregation. Accordingly, the incoming neighborhood of measurement point *i*, comprising all nodes from which it receives messages, is defined as follows:

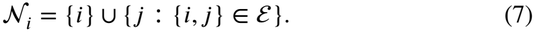

For each receiving node *i*, attention weights are computed based on the projected representations of its spatial neighbors and its own representation.

### 2.2. Graph Attention Encoding and Representation Reconstruction

Using *X* and 𝒢 defined in Section 2.1, the encoder maps each measurement point into a low-dimensional latent space by combining its gene expression profile with spatial neighborhood information. Specifically, gene expression features are first projected into a shared hidden space, followed by graph attention to learn the relative importance of neighboring points. The resulting attention-weighted features are aggregated to obtain the latent representation *Z*. The decoder then uses *Z* and 𝒢 to reconstruct the input expression matrix, with the reconstruction objective encouraging the latent representations to preserve the original expression information. Let *d*_*h*_ denote the hidden-layer dimension, and let 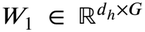 and 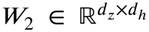 denote the encoding projection matrices. The initial feature projection for measurement point *i* is defined as

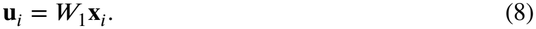

Each row of *W*_1_ defines a linear combination of the *G* gene expression features. As *W*_1_ is shared across all measurement points, the same projection is applied to every point, establishing a consistent feature space for attention computation and neighborhood aggregation. Consequently, **u**_*i*_ encodes only the expression profile of point *i*, while spatial information is incorporated in the subsequent graph attention and aggregation operations.

For each directed edge *j* → *i*, where *j* ∈ 𝒩_*i*_, graph attention quantifies the contribution of source node *j* to target node *i*. Given trainable attention vectors **a**_*s*_, 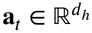, the attention scores and normalized weights are defined as

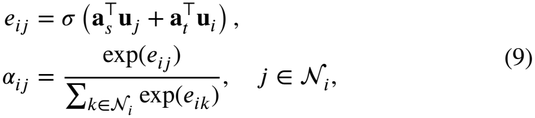

where *σ*(⋅) denotes the sigmoid function. The source- and target-specific attention parameters, together with target-wise normalization, yield asymmetric weights, i.e., *α*_*ij*_ ≠ *α*_*ji*_. The encoder aggregates neighboring features and projects them into the latent space:

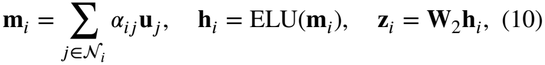

where ELU(*v*) = *v* for *v* ≥ 0 and exp(*v*) − 1 otherwise. The decoder reconstructs the input by mapping latent representations back to the hidden space, performing attention-weighted neighborhood aggregation, and projecting the resulting features into the gene expression space:

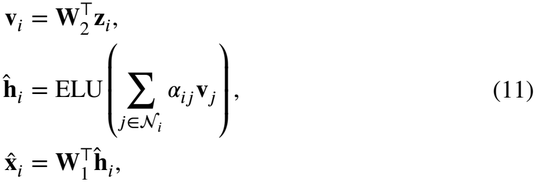

where 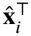 denotes the *i*-th row of the reconstructed matrix 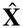. Reusing the encoder’s attention weights enables reconstruction gradients to update the attention parameters. The decoder uses transposed projection matrices, while its parameters are optimized independently of the encoder using a separate Adam optimizer. Following the STAGATE, the single-head backbone comprises four layers, with neighborhood aggregation and ELU activation in the first and third layers, and linear projections in the second and fourth layers.

### 2.3. Boundary Priors and Latent Space Disentanglement

Graph attention reconstructs each data point by aggregating its spatial neighbors’ representations. However, this aggregation may blur latent distinctions near spatial boundaries, causing neighboring points from different groups to become insufficiently separated and compromising downstream clustering. To address this issue, we introduce a separation penalty into the reconstruction objective to promote latent separation between dissimilar spatial neighbors. Specifically, each spatial edge is assigned a fixed dissimilarity weight *b*_*ij*_ based on the observed features of its endpoints before training. During training, the latent distance *d*_*ij*_ is computed from their encoder representations and evaluated against a predefined margin. Their joint formulation emphasizes edges with high feature dissimilarity but insufficient latent separation, thereby alleviating boundary-induced representation mixing.

To construct reliable edge weights, pairwise distances are computed in a reduced feature space rather than directly in the high-dimensional gene expression space, where variations across thousands of genes may distort dissimilarity estimates. Specifically, PCA is applied to the input matrix in Equation (5) to retain its dominant variation patterns. Let 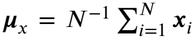 denote the mean expression vector, and let **U**_*q*_ ∈ ℝ^*G*×*q*^ contain the loading vectors of the leading *q* principal components. The resulting representation of measurement point *i* is defined as:

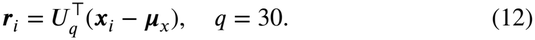

This projection yields a 30-dimensional representation for each measurement point, with pairwise distances reflecting dominant gene expression variations. In PCA space, vector magnitudes encode deviations from the mean expression profile, whereas angular differences characterize directional variations across principal components. To focus on directional dissimilarity independently of magnitude, each representation is normalized as follows:

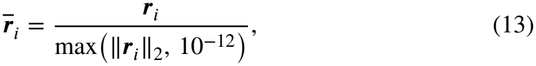

and compute the distance between 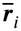 and 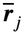:

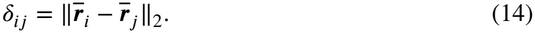

Expanding the squared Euclidean distance establishes its connection to cosine similarity:

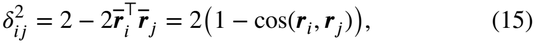

where larger *δ*_*ij*_ indicates greater directional dissimilarity in PCA space. To quantify edge-wise dissimilarity relative to the graph-wide distribution, we consider the undirected, self-loop-free edge set ℰ defined in Equation (6), with each edge counted once. Given *M* = |ℰ| > 0, the population mean and standard deviation of *δ*_*ij*_ are computed as follows:

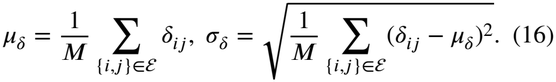

Next, we normalize the pairwise discrepancies across the graph produces the edge weights *b*_*ij*_:

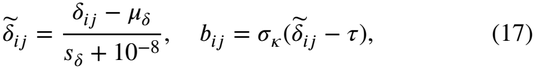

where *κ* and *τ* control the steepness of weight transition and sigmoid midpoint, respectively, with *κ* = 2 and *τ* = 1. This smooth weighting preserves all spatial edges while assigning larger fixed weights to stronger expression discontinuities, providing continuous soft-boundary priors during training.

To constrain relative positions of adjacent points in the latent space, we first normalize each latent vector as below:

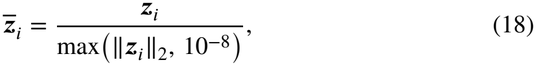

and then compute the Euclidean distance between neighboring representations:

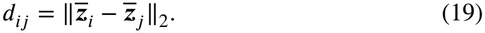

Since L2-normalized representations lie on the unit sphere, *d*_*ij*_ depends solely on directional differences rather than vector magnitudes. This normalization is used for the separation loss, while raw encoder outputs *Z* are retained for decoding and downstream clustering.

With a target margin *m* = 1, an edge incurs a penalty only when *d*_*ij*_ < *m*, proportional to its squared margin violation and scaled by *b*_*ij*_. Consequently, the penalty increases jointly with the latent separation deficit and the expression dissimilarity. Averaging across all undirected, self-loop-free edges defines the edge-weighted separation loss:

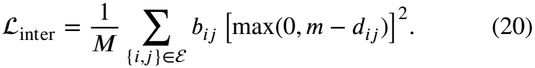

The loss averages the per-edge penalties over the *M* edges in ℰ, with *b*_*ij*_ scaling the penalty for each margin violation and edges satisfying *d*_*ij*_ ≥ *m* contributing zero. To characterize how edge weights influence the training signal, we define the unaveraged per-edge loss as *l*_*ij*_ = *b*_*ij*_ [max(0, *m* − *d*_*ij*_)]^2^. Its derivative with respect to the distance *d*_*ij*_ is:

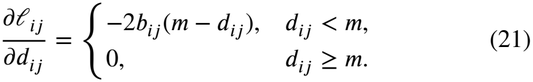

For *d*_*ij*_ < *m*, the negative derivative pushes *d*_*ij*_ upward to increase separation, scaling linearly with *b*_*ij*_ and the margin violation *m* − *d*_*ij*_ before vanishing smoothly at and beyond *m*. While Equation (20) captures this pairwise effect, shared parameters are jointly updated via backpropagation across all edge and reconstruction losses.

To visualize the spatial distribution of boundary priors across the tissue, we compute a boundary score *B*_*i*_ for each spot or measurement point *i* by averaging its incident edge weights over non-self neighbors:

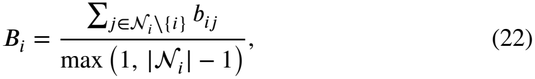

where *N*_*i*_ denotes the non-self neighbors of spot *i*, with the denominator set to 1 when *N*_*i*_ is empty. Larger *B*_*i*_ indicates stronger local expression discontinuities, as reflected by higher mean incident edge weights.

### 2.4. Spatial Map of Registered Slices in the Joint Space

To capture anatomical continuity across serial sections, we extend the intra-section graph with cross-slice edges connecting spatially proximal spots in adjacent sections. This unified graph enables joint aggregation of within-section and cross-section context during encoding and reconstruction. For the seven-section hippocampal dataset, pre-registered coordinates are mapped to a common in-plane coordinate system. Each spot is denoted by its section index *s*_*i*_ and planar coordinates **p**_*i*_ ∈ ℝ^2^, which determine cross-slice eligibility and spatial proximity, respectively. A distinct stacking-height offset is assigned to each section for 3D visualization.

Following the radius-based criterion in Subsection 2.1, we construct intra-slice edges between spots on the same section and cross-slice edges between spots on consecutive sections. An edge is included if the corresponding nonzero planar distance does not exceed the respective threshold, *r*_*s*_ or *r*_*c*_, with *i* < *j* ensuring unique edge representation:

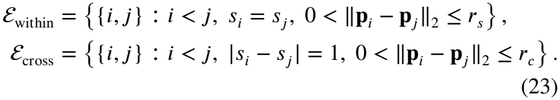

Merging the above intra- and cross-slice edges yields the non-self-loop edge set of the joint spatial graph:

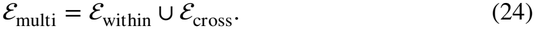

Across seven hippocampal sections, we jointly preprocess gene expression profiles and set *r*_*s*_ = *r*_*c*_ = 50 to compare the intra-slice graph ℰ_within_ and multi-slice graph ℰ_multi_. Both use bidirectional edges and self-loops, with attention normalized over active neighbors and boundary weights and separation loss evaluated on undirected, non-self-loop edges. Cross-slice connectivity depends only on registered planar distances and section adjacency; stacking heights are used solely for visualization. This controlled comparison isolates the effect of inter-slice connectivity.

### 2.5. Model Optimization and Downstream Evaluation

Training jointly optimizes expression reconstruction and latent separation. The decoder reconstructs the preprocessed expression profiles, while the separation loss aims to discourage spatially adjacent spots with dissimilar expression profiles from collapsing in latent space. The resulting embeddings support spatial domain identification and visualization, whereas reconstruction quality is assessed using the mean squared error (MSE) over all *N* spots and *G* genes:

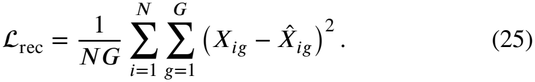

Accordingly, the training objective combines the reconstruction loss with the boundary-weighted separation loss in Equation (20). After the weight-increment phase, the separation coefficient is fixed at *λ*_inter_ = 0.01, yielding the iteration-wise objective:

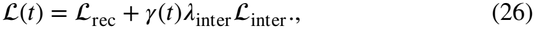

where the epoch-dependent weight *γ*(*t*) modulates the contribution of the disentanglement term to the training objective and is defined as

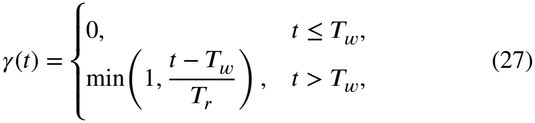

where *t* ≥ 1 denotes the training epoch, and *T*_*w*_ = *T*_*r*_ = 100 are the warm-up and ramp-up durations, respectively. The regularization weight *γ*(*t*) is set to zero during the first 100 epochs and linearly increased from 10^−4^ to 10^−2^ over the next 100 epochs, progressively strengthening latent separation after reconstruction warm-up. The boundary weights *b*_*ij*_ remain fixed throughout training. At each iteration, all spots in the active graph are processed jointly to compute both losses before backpropagation. Gradients are clipped to a global norm of 5, followed by Adam optimization for 1,000 iterations with a learning rate of 10^−3^ and weight decay of 10^−4^. Random seeds are set to 10 for model training and 0 for PCA. After optimization, the learned parameters generate the final embeddings **Z** and reconstructed profiles 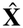.

The embeddings **Z** are used for spatial domain identification, with predicted labels mapped to the original coordinates for visualization. For datasets with predefined cluster counts, Gaussian mixture clustering is performed using mclust with seed 2020, specifying 7 clusters for DLPFC slice 151676 and STARmap, 4 for the seven-slice hippocampus dataset, and 5 for DLPFC slices 151669–151672 and 7 for the remaining slices in the 12-slice benchmark. Otherwise, Louvain community detection is applied to a directed, unweighted 15-nearest-neighbor graph constructed from Euclidean distances in **Z**, with seed 0 and resolution parameters of 0.5, 0.8, and 1.0 for the Slide-seqV2 olfactory bulb, Stereo-seq olfactory bulb, and adult mouse brain coronal section datasets, respectively. Spatial plots, UMAP, and PAGA provide complementary assessments of anatomical organization, embedding separation, and intercluster connectivity.

For datasets with manual annotations, predicted labels *Ŷ* are compared with ground-truth labels *Y* on annotated spots. Let *n*_*ab*_ denote the number of spots assigned to manual category *a* and predicted cluster *b*, and *n* the total number of annotated spots. The pair counts are defined as

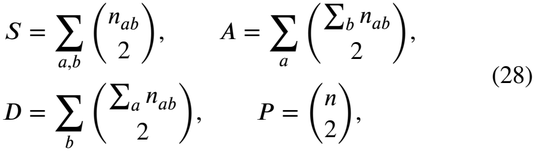

where *S* counts pairs co-assigned by both partitions, *A* and *D* count pairs sharing a manual category and a predicted cluster, respectively, and *AD*/*P* denotes the expected agreement under random assignment. Clustering performance is evaluated using the Adjusted Rand Index (ARI), Normalized Mutual Information (NMI), and Homogeneity Score (HS):

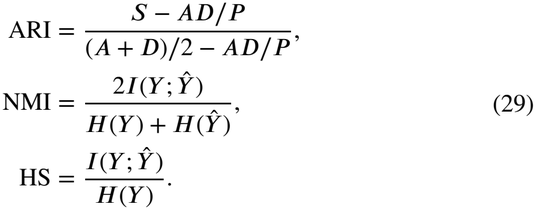

For gene expression reconstruction, decoder outputs are mapped to the original spot coordinates and compared against observed gene expression. Because the final decoder layer is linear, negative predictions are clipped to zero for visualization:

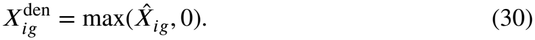

The reconstruction loss is computed from unclipped predictions 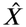 against the log-normalized input *X*^den^, ensuring consistency with the training objective. For visualization, independent per-plot scaling with 99th-percentile clipping highlights local spatial patterns, whereas shared scaling preserves comparability of absolute expression levels. Accordingly, reconstruction error quantifies expression fidelity, while spatial visualizations assess pattern preservation.

## 3. Experiments

### 3.1. Dataset

To evaluate performance across diverse settings, we benchmarked it on spatial transcriptomics datasets from five platforms (10x Visium, Slide-seq, Slide-seqV2, Stereo-seq, and STARmap) covering human and mouse brain tissues with varying spatial resolution and transcript sensitivity.

For quantitative benchmarking, we evaluated spatial domain identification on the 10x Visium human dorsolateral prefrontal cortex (DLPFC) dataset (Maynard et al., 2021), which comprises 12 tissue sections across three donors (3,498–4,789 spots per section) with manual annotations of cortical layers and white matter as ground truth. To assess scalability at finer spatial resolutions, we analyzed three high-resolution mouse datasets: two 10 *µ*m Slide-seqV2 datasets (Stickels et al., 2021) covering the hippocampus (19,285 spots) and olfactory bulb (20,139 spots), alongside a binned Stereo-seq olfactory bulb dataset (19,109 spots at approximately 14 *µ*m resolution). Finally, to test anatomical delineation across platforms and modalities, we examined mouse brain data spanning 10x Visium, Slide-seq, and STARmap, including a three-dimensional hippocampal reconstruction from seven consecutive Slide-seq sections (Rodriques et al., 2019) and a single-cell STARmap visual cortex dataset (1,207 cells, 1,020 genes; Wang et al., 2018), using Allen Brain Atlas anatomical annotations and *in situ* hybridization profiles as biological references.

In the preprocessing stage, spatial spots outside the tissue regions were first removed. Next, gene expression counts were normalized by library size and log-transformed using Scanpy. Following standard preprocessing procedures, we selected the 3,000 most highly variable genes as the original input features.

### 3.2. Comparison on DLPFC

To evaluate spatial domain identification on human dorsolateral prefrontal cortex (DLPFC) tissue sections, we used annotations of six cortical layers and white matter (WM) as ground truth (Fig. 2) and compared clustering accuracy against six baselines via the Adjusted Rand Index (ARI).

**Figure 2:**
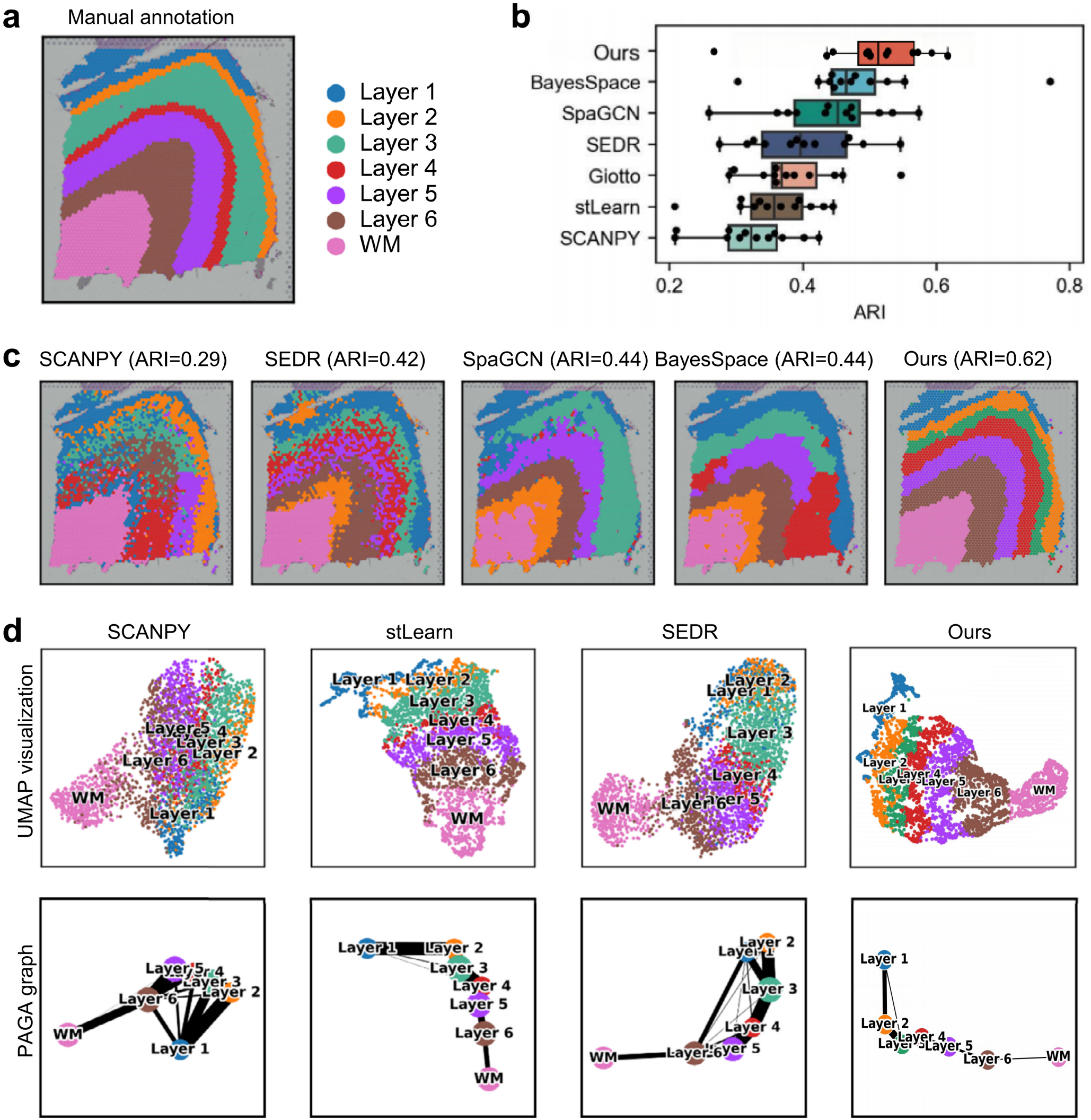
Spatial domain identification and representation analysis in the human dorsolateral prefrontal cortex (DLPFC). (a) Manual annotations of cortical Layers 1-6 and white matter (WM). (b) ARI distributions across 12 tissue sections for seven methods. (c) Spatial segmentation results and corresponding ARI values for a representative section. (d) UMAP embeddings (top) and PAGA graphs (bottom) for SCANPY, stLearn, SEDR, and BASGA.

Across the evaluated sections, BASGA achieves the highest median ARI (Fig. 2b). On the representative section (Fig. 2c), BASGA reaches an ARI of 0.62, outperforming SpaGCN and BayesSpace (0.44 each), SEDR (0.42), and SCANPY (0.29). Although SCANPY roughly captures the curved laminar trajectory, spots mix heavily across adjacent-layer boundaries; SpaGCN and BayesSpace produce smoother domains but miss the narrow Layer 4 band between Layers 3 and 5. In contrast, BASGA accurately delineates the curving Layer 4 contour and its separation from neighboring layers, matching manual annotations more closely (Fig. 2a,c). In addition, we examined whether the learned embeddings preserve superficial-to-deep cortical organization. In UMAP projection (Fig. 2d), BASGA forms a coherent progression from superficial to deep layers into the white matter, placing Layer 6 adjacent to the white matter. By comparison, SCANPY embeddings overlap substantially across layers, and SEDR fails to separate Layers 1 and 2. PAGA topology on manually annotated spots reinforces this finding: BASGA and stLearn recover a linear progression from Layers 1–6 into the white matter, whereas SCANPY and SEDR introduce spurious links between non-adjacent layers (Fig. 2). These spatial, embedding, and topological results show that BASGA preserves both domain boundaries and inter-layer organization in the cortex.

### 3.3. Mouse Hippocampal Structure Identification

As shown in Fig. 3(a), SCANPY (clusters 0–12) exhibits pronounced spatial fragmentation and cluster intermixing, whereas SEDR (clusters 0–3) produces coarse partitions that obscure fine-scale hippocampal and neighboring structures. In contrast, our BASGA (clusters 0–9) preserves local spatial continuity and delineates hierarchical anatomical boundaries with reduced cross-boundary smoothing and signal leakage. Consistent with the Allen Reference Atlas (in Fig. 3(b)), our segmentation resolves key hippocampal subfields, including CA1sp, CA2sp, CA3sp, and DG-sg, whose spatial distributions agree with the enrichment patterns of their corresponding marker genes, Itpka, Amigo2, Hs3st4, and Lrrtm4, respectively (Fig. 3(c)). This agreement supports the anatomical and molecular relevance of the identified spatial domains.

**Figure 3:**
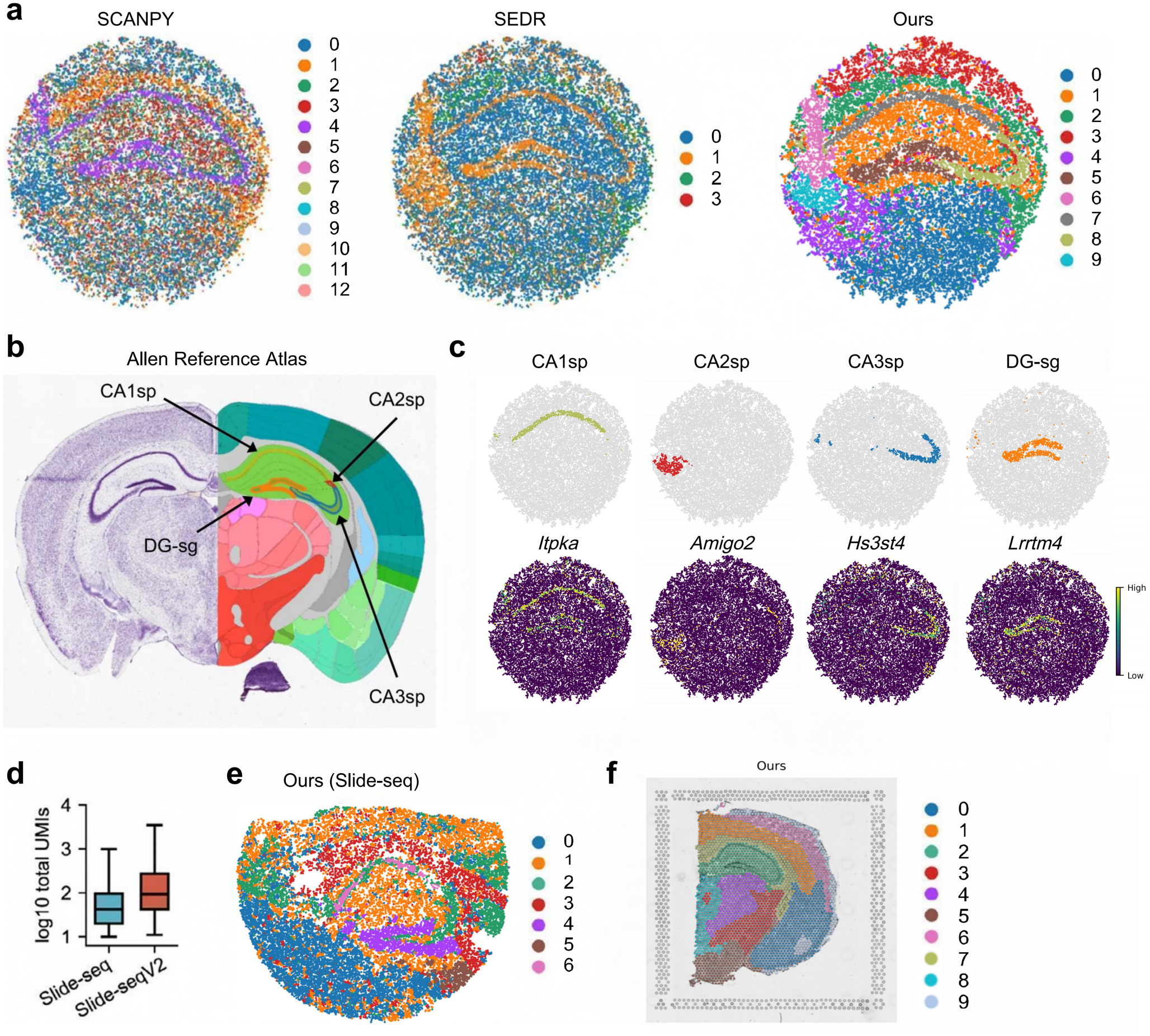
Spatial domain identification of our method in the mouse brain. (a) Hippocampal spatial domains from SCANPY, SEDR, and our method. (b) Allen Reference Atlas reference. (c) Localization of CA1sp, CA2sp, CA3sp, and DG-sg with marker expression (*Itpka, Amigo2, Hs3st4, Lrrtm4*). (d) Total UMI distributions (log_10_) across Slide-seq and Slide-seqV2. (e-f) Spatial domains identified by our method on Slide-seq and an additional section/platform.

To evaluate the robustness across various platforms and sequencing depths, Fig. 3(d) compares the distributions of log_10_(total UMIs), showing lower transcript counts for Slide-seq than for Slide-seqV2, consistent with reduced capture sensitivity and increased data sparsity. Despite this difference, our method recovers distinct arc-like and layered architectures, together with well-defined regional contours, on Slide-seq (classes 0–6; Fig. 3(e)). It also produces spatially coherent domains that closely follow tissue boundaries in an independent section (classes 0–9; Fig. 3(f)), providing further evidence of its generalization across platforms, sequencing resolutions, and tissue arrangements. These results demonstrate that our method resolves fine-grained anatomical structures while balancing boundary preservation and local spatial coherence, with consistent performance under variations in tissue organization, platform, and sequencing depth.

### 3.4. Spatial Domain Identification in the Mouse Olfactory Bulb

As shown in Fig.4, across bilateral and localized olfactory bulb sections, our method consistently outperforms SCANPY and SEDR in resolving concentric laminar architectures, thin boundaries, and fine-grained anatomical domains (Fig. 4(a)–(d)). In Fig. 4(b), SCANPY (clusters 0– 4) roughly separates inner and outer regions with substantial cluster mixing, whereas SEDR (clusters 0–8) produces discontinuous and asymmetric layers. In contrast, BASGA (clusters 0–8) recovers symmetric, continuous, and sharply delineated concentric structures, capturing the laminar hierarchy from the central RMS and GCL through the thin MCL/IPL layers to the outer EPL, GL, and ONL. Consistent with the Allen Reference Atlas (Fig. 4(c)), the localized segmentation in Fig. 4(d) further highlights the limitations of SCANPY, which exhibits excessive fragmentation, and SEDR, which misses fine-scale structures due to coarse partitioning. BASGA (clusters 0–10) instead resolves coherent longitudinal bands and distinctly identifies the AOB and AOBgr in the upper-right region.

**Figure 4:**
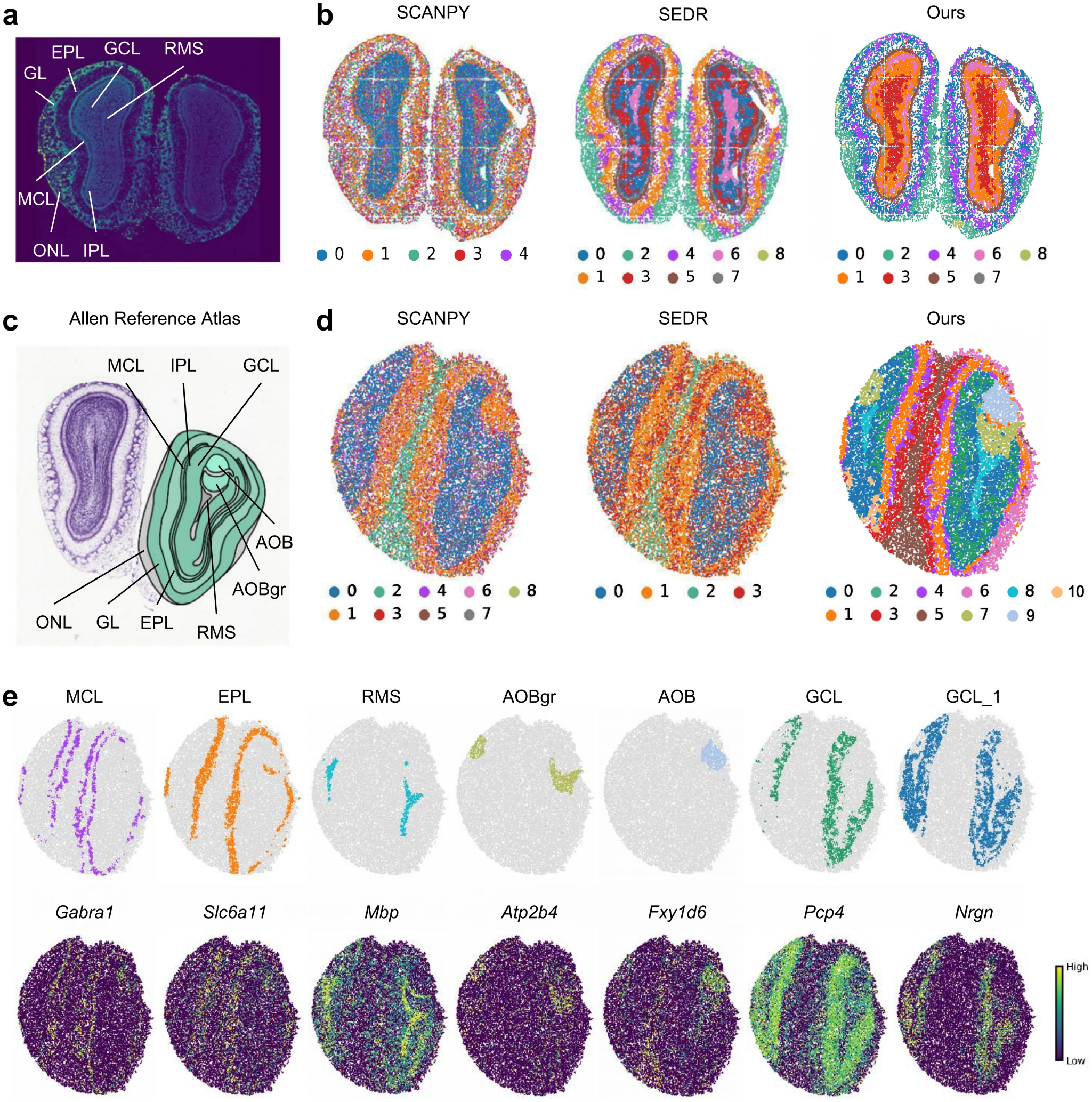
Performance on mouse olfactory bulb spatial transcriptomics. (a) Bilateral anatomical annotations (ONL, GL, EPL, MCL, IPL, GCL, and RMS). (b) Concentric layer segmentation by SCANPY, SEDR, and BASGA. (c) Allen Reference Atlas annotations of the olfactory bulb and accessory olfactory bulb (AOB and AOBgr). (d) Fine-grained domain segmentation in a local region by the three methods. (e) Spatial distributions of seven identified subregions (MCL, EPL, RMS, AOBgr, AOB, GCL, and GCL_1) and their corresponding marker genes (*Gabra1, Slc6a11, Mbp, Atp2b4, Fxy1d6, Pcp4, and Nrgn*).

The molecular correspondence further supports the biological relevance of these domains (Fig. 4(e)): MCL, EPL, RMS, AOBgr, and AOB exhibit spatial enrichment of *Gabra1, Slc6a11, Mbp, Atp2b4*, and *Fxy1d6*, respectively. Moreover, the separation of GCL into GCL and GCL_1 is supported by their complementary *Pcp4* and *Nrgn* expression patterns, providing evidence of biologically meaningful sublayer resolution. These results demonstrate that BASGA resolves complex laminar and localized olfactory bulb structures while preserving spatial continuity and boundary precision, with molecular evidence supporting the identified domains.

### 3.5. Spatial domain identification in mouse brain hemispheres

Compared with the mouse brain hemisphere in Fig. 5a, our proposed BASGA (clusters 0–19; Fig. 5b) achieves finer-grained anatomical parcellation than SCANPY (clusters 0– 17) and SEDR (clusters 0–13), while preserving spatial continuity. In particular, it delineates the lateral cortical laminae, the mid-to-upper hippocampal region and its constituent subregions, as well as compact internal domains, with reduced boundary leakage and spatial fragmentation. The mean bidirectional attention map (Fig. 5c, 0.050–0.250) exhibits pronounced responses along the tissue periphery and internal anatomical interfaces, suggesting that the attention mechanism captures boundary-related structural cues and supports more precise domain delineation.

**Figure 5:**
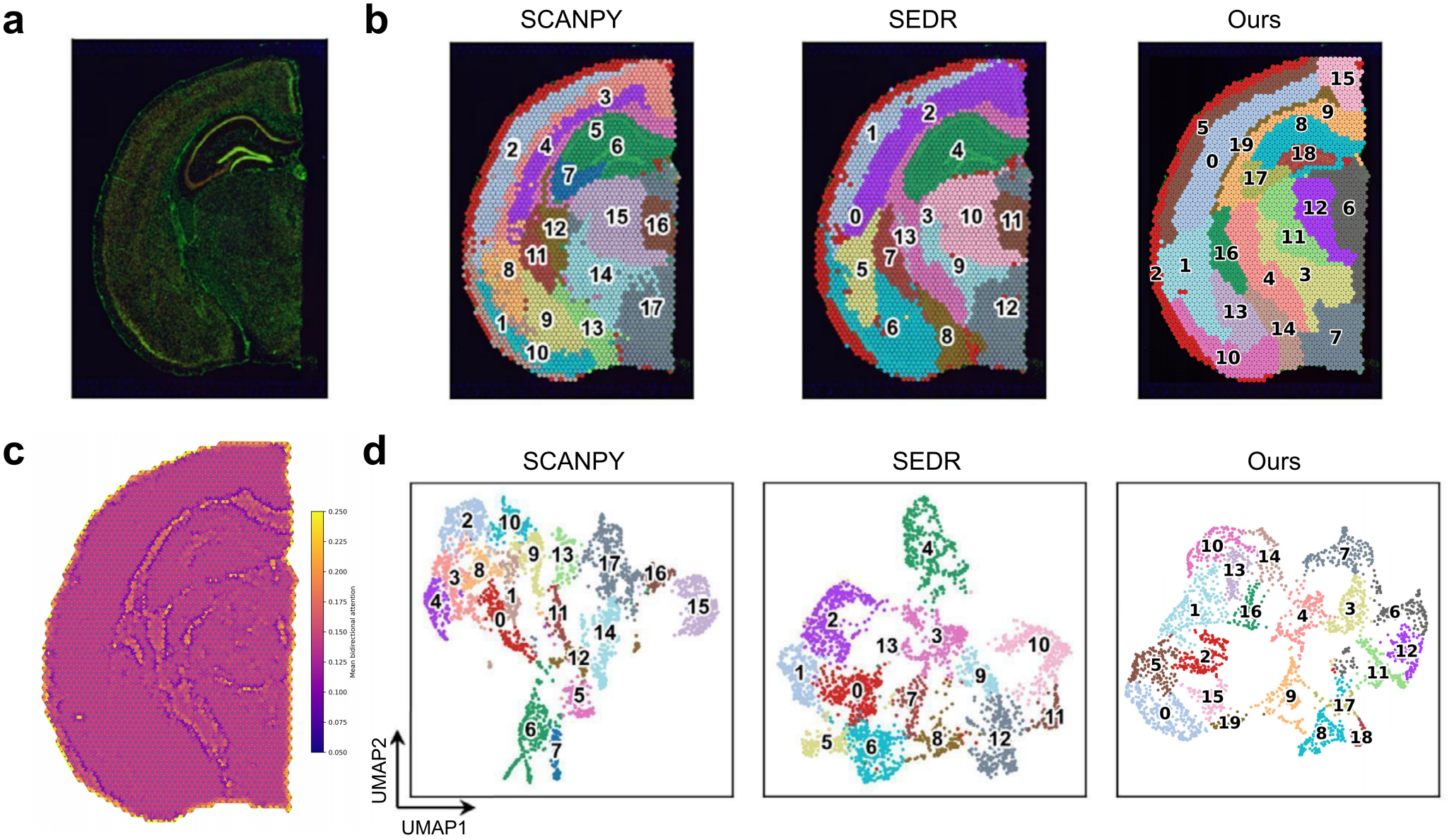
Spatial domain identification and representation analysis in mouse brain hemispheres. (a) Reference tissue images; (b) spatial domain segmentation by SCANPY, SEDR, and Ours; (c) spatial distribution of mean attention weights; and (d) UMAP embeddings of learned representations across methods..

The UMAP projection in Fig. 5d further demonstrates the discriminative capacity of the learned representations. Compared with the overlapping clusters produced by SCANPY and the dispersed peripheral distributions of SEDR, our method yields more compact and distinctly separated clusters in the latent space. Collectively, these results demonstrate that our method captures fine-grained anatomical organization while preserving spatial coherence and improving inter-domain discrimination in the latent representation space.

### 3.6. Multi-Slice 3D Spatial Transcriptomics Integration

Fig. 6 compares spatial domain identification and cross-slice integration using 2D and 3D shared nearest neighbor (SNN) graphs on multi-slice spatial transcriptomics data. As illustrated in Fig. 6(a), seven serial sections are stacked to reconstruct the 3D tissue architecture, preserving anatomical continuity along the tissue axis despite geometric misalignment, thickness variations, and batch effects. Fig. 6(b) illustrates the two graph construction strategies. The 2D SNN graph captures only intra-slice neighborhoods, whereas the 3D SNN graph additionally establishes connections between neighboring spots across adjacent sections to incorporate inter-slice spatial context. As shown in Fig. 6(c), the 2D SNN graph identifies four major spatial domains but exhibits label inconsistency and irregular boundaries across adjacent sections. Its UMAP embedding (Fig. 6(d)) also reveals partial cluster overlap and section-dependent grouping. In contrast, the 3D SNN graph produces more continuous domain structures and smoother boundaries across sections (Fig. 6(e)), with reduced local fragmentation. Its UMAP embedding (Fig. 6(f)) further exhibits more compact and better-separated domain clusters, accompanied by more uniform mixing of spots from different sections within each domain.

**Figure 6:**
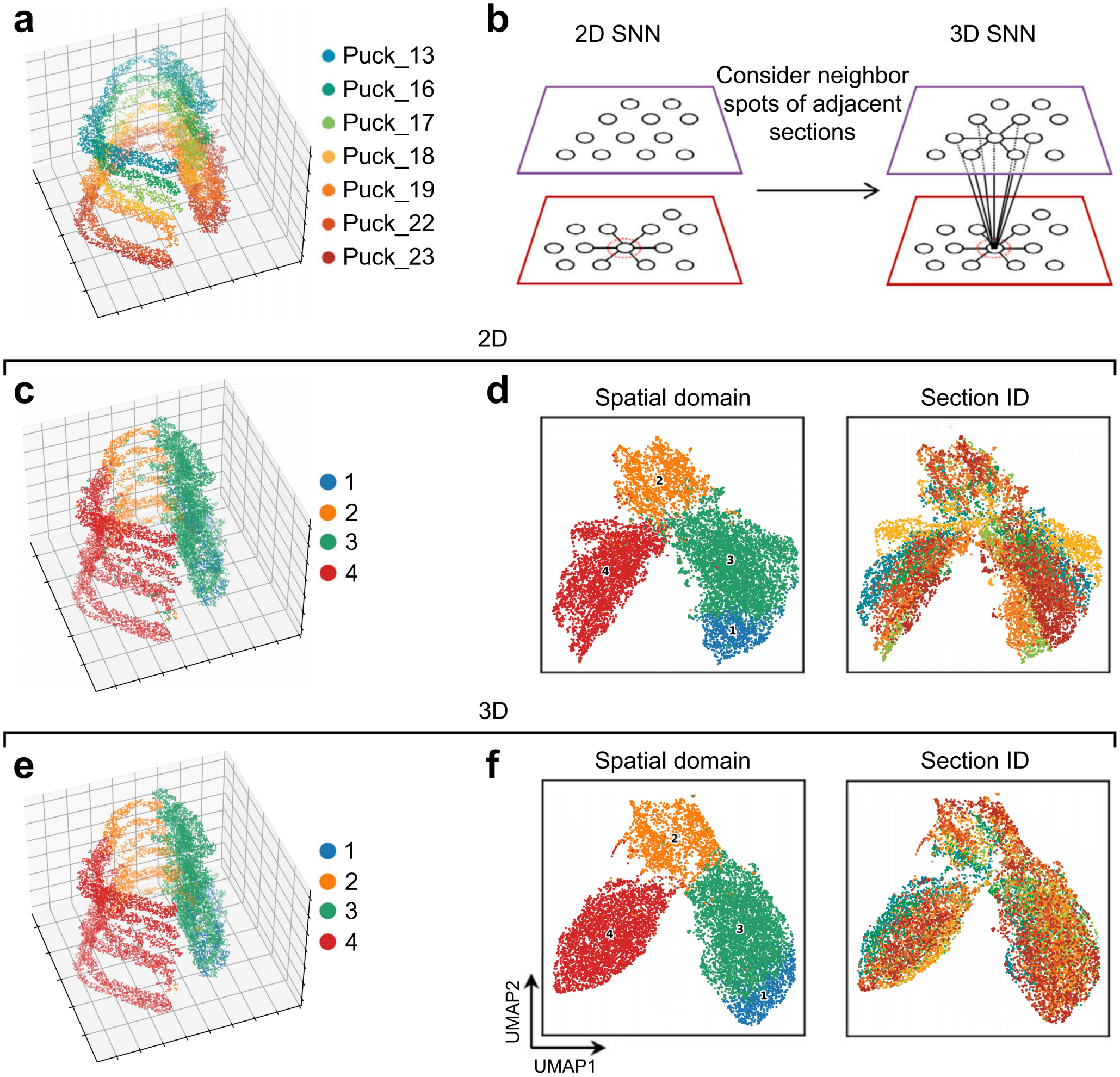
Performance comparison between 2D SNN and 3D SNN on seven serial spatial transcriptomics sections (`Puck_13`-`Puck_23`), showing (a) the 3D multi-slice stack, (b) 2D vs. 3D SNN construction, (c, d) 3D spatial domains and UMAP projections (by domain and section ID) for 2D SNN, and (e, f) improved vertical continuity and cross-slice integration achieved by 3D SNN.

These results indicate that incorporating cross-slice neighborhood connections extends the spatial context beyond individual sections, improving 3D domain continuity and cross-slice representation consistency while mitigating the effects of local alignment discrepancies and section-specific variations.

## 4. Conclusion

In this study, we proposed BASGA, a boundary-aware spatial graph autoencoder that integrates graph attention-based reconstruction with boundary-weighted latent separation to preserve molecular discontinuities while exploiting local spatial context. Evaluations across five spatial transcriptomics platforms demonstrate its effectiveness in identifying fine-grained anatomical domains. BASGA achieves the highest median ARI on the DLPFC dataset and accurately resolves hippocampal and olfactory bulb structures, with the identified domains supported by anatomical references and marker gene expression. Furthermore, cross-section graph integration improves domain continuity and representation consistency across serial tissue sections, facilitating more coherent three-dimensional tissue reconstruction. These findings highlight the potential of BASGA for robust spatial domain identification across diverse platforms and tissue architectures. Future work will focus on adaptive neighborhood construction and improved cross-section integration to further enhance its generalizability across tissues and spatial resolutions.

## Declaration of Generative AI Use

During the preparation of this manuscript, the authors used ChatGPT to assist with language editing, grammar correction, and improving the clarity and readability of the text. The authors carefully reviewed and revised all AI-assisted content and take full responsibility for the accuracy, integrity, and originality of the work. The AI tool was not used to generate research data, conduct experiments, or interpret the experimental results.

## CRediT authorship contribution statement

**Shuwen Liu:** Conceptualization, Methodology, Software, Validation, Writing - Original Draft. **Wenjing Li:** Formal analysis, Data Curation, Validation, Writing - Review & Editing. **Wenming Cao:** Supervision, Methodology, Resources, Writing - Review & Editing, Funding acquisition.

